# Whose outcome and how reliable: Dissociating agency and reliability in the perception of action outcomes

**DOI:** 10.64898/2026.12.06.771463

**Authors:** Evgenia-Charikleia Lazari, Nalani Eicker, Toemme Noesselt, Argiro Vatakis

## Abstract

The sense of agency (SoA) includes the subjective experience of controlling one’s actions and their consequences. This experience is commonly captured by two markers: intentional binding (IB) - the perceived temporal attraction between a voluntary action and its outcome - and sensory attenuation (SA) - the suppression of neural responses to self-generated vs. externally generated events. Recently, SoA has been proposed to arise from a Bayesian cue integration process, motivated primarily by findings on IB and action binding. On this account, IB reflects a reliability-weighted estimate of action and outcome timing cues. However, it remains untested whether outcome binding and SA follow reliability-weighting estimates. We used a simultaneity judgment task with self- or externally-generated auditory outcomes varying in reliability. Voluntary action produced a robust outcome-binding effect (∼33 ms), and lower intensity tones tended to be perceived as earlier. However, binding magnitude did not differ across reliability levels, and there was no evidence of a reliability-dependent temporal precision benefit specific to voluntary action. Electrophysiologically, SA did not scale monotonically with reliability and was evident exclusively at the N1, not the P2, consistent with these components reflecting distinct aspects of agency. Thus, action and outcome reliability shape perception through separable, additive mechanisms, challenging cue integration accounts of outcome binding and supporting a predictive, pre-activation based mechanism. These findings add to our understanding of the processes underlying behavioural and neural markers of agency and can inform how such processes might be investigated in clinical populations and altered states of consciousness, marked by disruptions in agency.

## Introduction

The sense of agency (SoA; i.e., the experience of authoring one’s own actions and their consequences) is a fundamental feature of human experience, yet rarely the object of explicit reflection (Haggard, 2005, 2017). To infer the presence or absence of SoA, scientific investigations rely on implicit correlates of voluntary action, drawn from both behaviour and brain activity. Behaviourally, the most prominent marker of SoA is intentional binding (IB; i.e., the perceived temporal attraction between a voluntary action and its outcome; Moore & Obhi, 2012). Haggard et al. (2002) found that actions causing tones were systematically perceived as occurring later (action binding), and the tones themselves earlier (outcome binding), relative to the same events judged in isolation. Perceptually, sensory consequences of voluntary actions are perceived as less intense than physically identical, externally-generated stimuli (Blakemore et al., 1998, 1999), with correspondingly suppressed cortical responses (Timm et al., 2014), a phenomenon known as sensory attenuation (SA). SA is widely attributed to a forward model in which an efference copy of the motor command cancels the predicted reafferent signal, thereby distinguishing self- from externally-generated events. Despite both serving as SoA markers, neither IB nor SA correlates with explicit SoA judgments (Dewey & Knoblich, 2014), suggesting that these implicit measures tap into different processes of self-attribution that jointly constitute the multidimensional experience of SoA.

Although IB and SA do not correlate across participants (Dewey & Knoblich, 2014), both are modulated by predictive along with postdictive information, such as action-outcome contingency (IB: Moore et al., 2009; SA: Han et al., 2022) and outcome valence (IB: Yoshie & Haggard, 2013; SA: Majchrowicz & Wierzchoń, 2021). Purely postdictive accounts, such as the theory of apparent mental causation (Wegner & Wheatley, 1999), and purely predictive accounts, such as the comparator model (Frith et al., 2000), each capture only one source of SoA. A promising candidate that unifies both is optimal cue integration (Synofzik et al., 2013). Recent computational models (Legaspi & Toyoizumi, 2019; Tanaka, 2024) treat the perceived onset of an action and its outcome as two noisy temporal estimates combined via Bayesian cue integration, in which cues are weighted by the inverse of their variance (i.e., their perceptual reliability) to produce a statistically optimal percept and enhance behavioural performance (Ernst & Banks, 2002). If SoA arises from such a process, its behavioural (IB) and/or neural (SA) measures should follow the reliability-weighting principles that govern integration in perception.

Two studies, to our knowledge, have directly tested cue integration’s predictions for actions producing auditory outcomes. Wolpe et al. (2013) showed action binding was systematically reduced as outcome reliability decreased, and Klaffehn et al. (2021) similarly found action binding was stronger when the action was uncertain and the effect certain. For outcome binding, however, evidence remains inconclusive. Wolpe et al. found that outcome binding increased with tone uncertainty, but this effect was driven by a shift in the baseline tone judgment rather than the operant condition, whereas Klaffehn et al. found a significant difference between certain and uncertain outcomes only in a secondary, non-parametric test. Moreover, both studies relied on the Libet clock paradigm, whose visuospatial, cross-modal monitoring demands (i.e., timing an auditory onset against a moving clock hand) invite flash-lag type illusions (Baldo & Caticha, 2005). Finally, no study to date has tested whether neurophysiological markers of SoA (i.e., SA) also follow cue integration principles.

In the present study, therefore, we address these gaps using a simultaneity judgment task in which self- or externally-generated auditory outcomes were presented at three reliability levels, manipulated via physical intensity, while both behavioural (outcome binding and temporal precision) and electrophysiological (N1 and P2 amplitudes) read-outs were recorded. According to a reliability-weighting account of SoA, outcome binding and/or sensory attenuation (i.e., N1 suppression) should strengthen as reliability decreases. Additionally, as cue integration enhances perceptual precision (Ernst & Bülthoff, 2004), we should also observe lower variability (σ) in temporal judgments of self-generated relative to externally-generated tones.

## Methods

### Participants

G*Power was used to perform an a priori power analysis for a 2 (Action: Action, No Action) × 3 (Signal Reliability: High, Medium, Low) repeated measures ANOVA on the point of subjective simultaneity (PSS; i.e., the audio-visual delay at which “synchronous” judgments peak relative to “asynchronous” or “auditory/visual-first” judgments; Stone et al., 2001). We adopted Cohen’s convention for a medium effect (*f* = 0.25). This effect size estimate was entered into the power analysis with the following input parameters: α = 0.05, power = 0.95, number of measurements = 6. The power analysis results suggested that a minimum of *N* = 28 participants was required to detect a difference between PSS across conditions with 95% probability.

We recruited 33 participants assuming that some may not follow the experimental instructions or complete the study. Three participants were excluded due to problems in data acquisition, resulting in a final dataset of 30 participants. Participants (11 women) were aged between 19 and 36 years old (*M* = 26.43, *SD* = 3.73) with normal or corrected-to-normal vision and hearing. They were recruited through online advertisements, social media posts, and the SONA participant management system (Sona Systems Ltd.). They participated voluntarily for their own interest, for extra credit course opportunities offered by the University, or were compensated at a rate of €10 per hour. When they expressed interest in participating, eligible individuals were provided with detailed information about the experimental procedure and signed the informed consent documentation. Individuals with a history of neurological or psychiatric conditions or extensive musical training were excluded from participation. This study was approved by the ethics committee of the Otto-von-Guericke-University Magdeburg (224/25) and the Panteion University of Social and Political Sciences (10/26-02-2026).

### Apparatus

The experiment was programmed and run on MATLAB R2024b (Mathworks, USA) with the Psychtoolbox-3 package (Brainard, 1997) on a computer running Linux Ubuntu 24.04. Stimuli were presented on a 24-inch LG monitor (model: 24GN60R-B; 1920 × 1080 pixels; 60 Hz refresh rate). Auditory stimuli were delivered binaurally through Beyerdynamic DT 770 M 80 Ω headphones. The action device was an AKAI LPK-25 MK2, a compact USB-MIDI controller with 25 mini keys (348 × 102 × 38 mm), placed on the table directly in front of the participant, within comfortable reach of their dominant hand. Participants pressed a designated key on the piano keyboard connected to the PC to trigger the auditory outcome.

EEG was recorded continuously using a BioSemi ActiveTwo system (BioSemi, Amsterdam, Netherlands) with a 64-channel cap following the 10-20 placement, sampled at 2048 Hz. Two additional electrodes served as the Common Mode Sense (CMS) and Driven Right Leg (DRL) references, functioning as the active reference and feedback ground, respectively. Three external electrodes were used for EOG recording: two were placed infraorbitally and supraorbitally to the left eye to capture vertical eye movements, and one placed at the outer canthus of the left eye to capture horizontal eye movements. Two additional electrodes were placed on the left and right mastoids for offline re-referencing. Electrode offsets were kept below ±20 mV. Trigger signals were sent via parallel port and recorded on a dedicated trigger channel.

### Stimuli

The visual stimulus consisted of a 50 ms white flash presented on the computer monitor. The auditory effect was a 50 ms, 1000 Hz pure tone (including 5 ms raised-cosine onset and offset ramps) delivered binaurally through headphones at one of three intensity levels: 75 (High reliability), 55 (Medium reliability), and 35 dB SPL (Low reliability). Intensity levels were verified using a calibrated sound level meter (Voltcraft SL-320, IEC 651 Type II) to ensure accurate delivery at the intended SPL values and were selected to span a perceptually meaningful range while remaining clearly audible across all three conditions, with the Low reliability tone being faint, but robustly detectable under the quiet experimental conditions.

### Design and Procedure

Upon arrival on each session day, participants first underwent EEG setup and were then seated inside a dimly lit and quiet sound attenuated chamber, approximately 60 cm from the computer monitor. The experiment was conducted across two separate sessions scheduled no more than three days apart. The order of the Action and No Action sessions was counterbalanced across participants to prevent order effects, with each completed on a separate day.

The Action session began with a 70-trial Motor Only block. On each trial, a fixation cross appeared and participants pressed a single designated piano key with the index finger of their dominant hand, at their own pace, upon which the fixation cross disappeared. After a jittered inter-trial interval (3100-3900 ms), the next trial’s fixation cross appeared. This was followed by a 100-trial Adaptation block, in which participants experienced the full action-effect sequence (i.e., a piano keypress followed by a tone delivered 250 ms later) across all three reliability conditions (Low, Medium, High), presented in a randomized order, to familiarize themselves with the action-effect sequence. Each trial began with a blank screen presented for a jittered interval (300-700 ms). A fixation cross then appeared and remained on screen until the participant pressed the piano key. The fixation cross then disappeared, and the tone was delivered 250 ms after the keypress. Following tone offset, a jittered inter-trial interval (3400-3800 ms) preceded the start of the next trial.

In the main experiment (see Figure 1), each trial began with a blank screen for a jittered interval (300-700 ms), followed by the presentation of a fixation cross. At their own pace, participants pressed the designated piano key, upon which the fixation cross disappeared, and a 50 ms auditory tone was triggered always at a fixed interval of 250 ms after the keypress, at one of the three reliability levels (i.e., High, Medium, Low). In both sessions, a 50 ms flash was presented from the computer monitor at one of nine randomly assigned stimulus onset asynchronies (SOAs) relative to the action effect (0, ±60, ±100, ±150, and ±200 ms). Negative SOAs indicate flash-first presentations, while positive SOAs denote effect-first presentations. For example, an SOA of +60 ms indicates that the flash appeared 60 ms after the action effect and, thus, 310 ms after the participant’s action. An SOA of -60 ms indicates that the flash appeared 60 ms before the action effect and, thus, 190 ms after the participant’s action. In trials with an SOA of 0 ms, action effect and flash coincided in time, both in their onset and offset. Following the last stimulus, a jittered blank interval (1300-1800 ms) preceded the response prompt, after which participants judged whether the tone and the flash had been presented simultaneously or asynchronously by pressing ‘S’ for synchronous or ‘A’ for asynchronous on the computer keyboard (i.e., the simultaneity judgment task).

**Figure 1.**
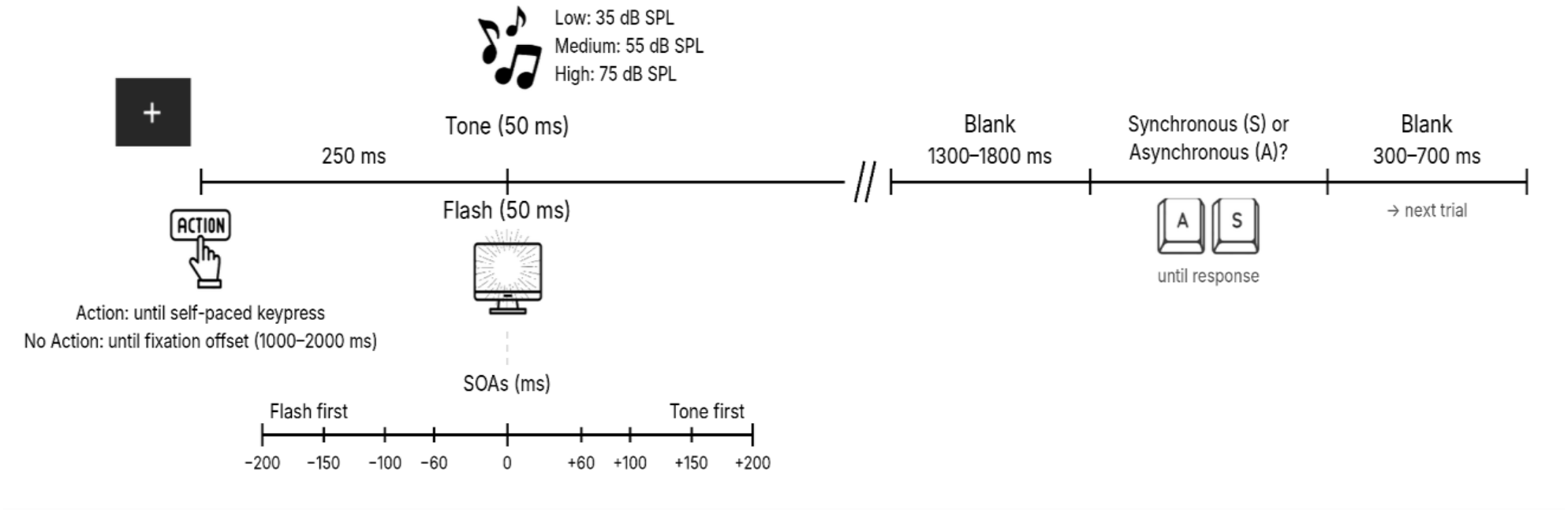
Main Experiment Task. *Note.* Schematic illustration of the trial structure, shared by the Action and No Action session; the sessions differed only in the event that started the trial (t = 0). Each trial began with a blank screen (300-700 ms), followed by a fixation cross. In the Action session, the fixation cross remained on screen until the participant pressed a designated piano key; in the No Action session, it disappeared automatically after a random interval of 1000-2000 ms. A 50 ms auditory tone was delivered 250 ms after t = 0 (keypress or fixation offset) at one of three reliability levels (Low: 35 dB SPL, Medium: 55 dB SPL, High: 75 dB SPL). In both sessions, a 50 ms visual flash was presented at one of nine stimulus onset asynchronies (SOAs: ±200, 150, 100, 60, and 0 ms) relative to tone onset. Negative SOAs indicate flash-first presentations, and positive SOAs tone-first presentations. Following the last stimulus, a blank interval of 1300-1800 ms preceded the response prompt, at which participants indicated whether the tone and flash had been presented synchronously (S) or asynchronously (A) by keyboard press. After the response, a blank interval of 300-700 ms preceded the next trial. The timeline is drawn to scale from t = 0 to 500 ms; intervals after the axis break (//) are not to scale.

The No Action session began with a 100-trial Adaptation block, in which participants passively listened to the same tones used in the Action session, presented externally rather than self-initiated. Each trial began with a blank screen presented for a jittered interval (300-700 ms). A fixation cross then appeared and remained on screen for a randomly determined interval of 1000-2000 ms. Upon fixation offset, a tone was delivered 250 ms later at one of the three reliability levels (High, Medium, or Low). Following tone offset, a jittered inter-trial interval (3400-3800 ms) preceded the start of the next trial.

The main experiment of the No Action session followed the same trial structure as the Action session (see Figure 1), with one key difference: trials were not self-initiated by a keypress. Instead, the fixation cross remained on screen for a randomly determined interval of 1000-2000 ms and then disappeared automatically. The tone was delivered 250 ms after fixation offset, and the flash was presented at the designated SOA relative to tone onset, exactly as in the Action session. Following the last stimulus, a jittered blank interval (1300-1800 ms) preceded the response prompt.

In both sessions, each SOA was repeated 20 times per reliability level, resulting in 540 trials per block (9 SOAs × 20 repetitions × 3 reliability levels). SOAs and reliability levels were presented in a randomized order within each block, with a self-paced break provided every 70 trials to minimize fatigue. Each session lasted approximately 2-2.5 hours, including informed consent and eligibility screening, EEG setup, the experimental task with scheduled breaks, and debriefing.

Prior to the main experiment in both sessions, participants completed a 9-trial practice block to facilitate task comprehension. Practice trials were drawn from three SOAs (-250, 0, and +250 ms), each paired with all three reliability levels, presented in a randomized but fixed order identical across all participants.

### Behavioural Results

For each participant, an overall psychometric function was first fitted per Action condition by averaging the proportion of “synchronous” responses across all three tone reliability levels at each SOA, resulting in two overall functions per participant. A psychometric function was then fitted separately for each combination of reliability level (High, Medium, Low) and Action condition (Action, No Action), resulting in six additional psychometric functions per participant (see Figure 2).

**Figure 2.**
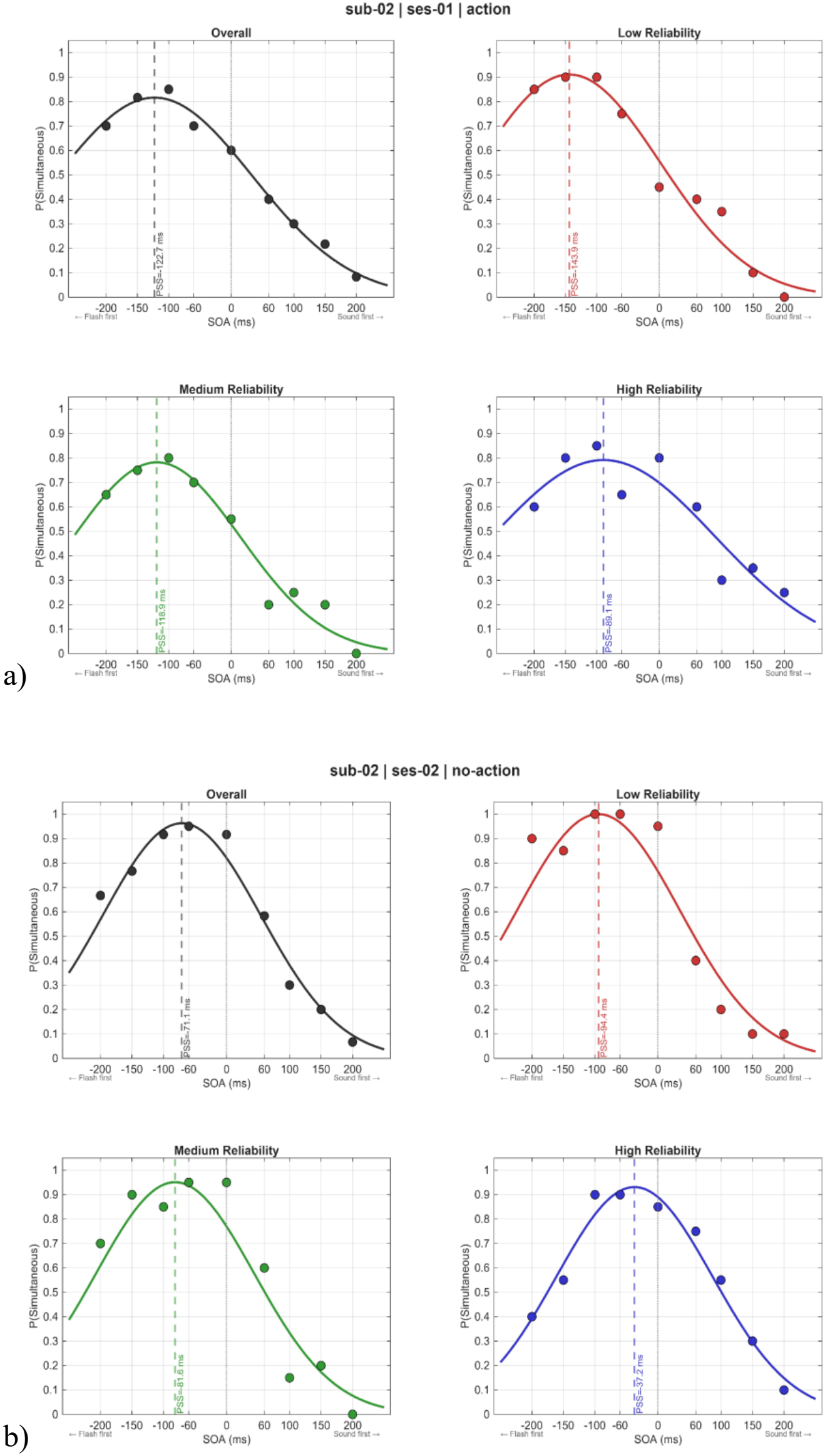
Representative Psychometric Functions for a Participant in the Action and No Action Sessions. *Note*. Proportion of “synchronous” responses as a function of stimulus onset asynchrony (SOA) for one representative participant in the Action session (a) and the No Action session (b). In each session, the top-left panel shows the overall psychometric function, pooled across the three tone reliability levels. The remaining panels show the functions for the Low (35 dB SPL; red), Medium (55 dB SPL; green) and High (75 dB SPL; blue) reliability conditions. Filled circles show the observed proportions (20 trials per SOA in each reliability condition; 60 per SOA for the overall function). Solid lines show the best-fitting Gaussian functions, estimated by maximum likelihood. Dashed vertical lines mark the point of subjective simultaneity (PSS; the mean, μ, of the fitted function), and the dotted vertical line at 0 ms marks physical simultaneity. Negative SOAs indicate flash-first presentations, and positive SOAs tone-first presentations. A PSS to the left of 0 ms indicates that the flash had to precede the tone to be perceived as simultaneous. The width of each function (σ) indexes the range of SOAs over which the stimuli were judged synchronous.

Model fitting was performed in MATLAB R2024b using Maximum Likelihood Estimation (MLE), in which the probability of a synchronous judgment at a given SOA is modelled as a Gaussian function of the form (Stone et al., 2001):

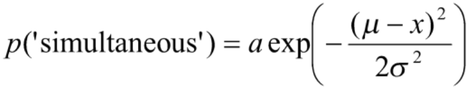

where *a* denotes the peak probability of a “simultaneous” response at the PSS, *μ* denotes the mean of the distribution and corresponds to the PSS, *σ* denotes the standard deviation of the distribution and *x* denotes any given SOA.

From the fitted model, two measures were extracted per condition. The PSS was taken directly as *μ*, the mean of the fitted Gaussian, and reflects the time point at which a participant was most likely to judge the tone and the flash as synchronous. A more negative PSS indicates that the flash needed to precede the tone for simultaneity to be perceived, reflecting a temporal attraction of the tone towards the start of the trial. As in prior audiovisual work, the PSS is expected to be negative in all conditions, requiring the tone to follow the flash for the two to be perceived as simultaneous (Zampini et al., 2003), consistent with the faster transduction and shorter neural transmission times of the auditory relative to the visual system (e.g., Arrighi et al., 2006). Outcome binding was computed as the difference in PSS between conditions (PSS No Action - PSS Action), so that positive values indicate that the tone was perceived earlier, that is, closer to the action, when self-generated. The standard deviation *σ* was extracted directly as the parameter of the fitted model. All PSS and σ values were submitted to further statistical analysis.

Four participants were excluded because of poor psychometric fits (i.e., PSS estimates outside the range constrained by the tested SOAs in at least one condition), with σ estimates additionally exceeding ±3 SD from the group mean in three of them, resulting in a final sample of *N* = 26. For repeated measures ANOVA Greenhouse-Geisser corrected degrees of freedom were applied, whenever Mauchly’s test indicated a violation of sphericity. For all post-hoc comparisons, Bonferroni-corrected pairwise t-tests were applied, with significance set at *p* <.05. To complement null hypothesis significance testing and provide quantifiable evidence for both the presence and absence of effects, Bayesian repeated measures ANOVAs (JASP, default Cauchy prior, r = 0.5) were additionally conducted for all main analyses (Harms & Lakens, 2018).

### Manipulation Check: Standard Deviation of Psychometric Curves (σ)

To ensure that changes in auditory intensity were actually manipulating perceptual reliability, a 2 × 3 repeated measures ANOVA was conducted on the standard deviation of the psychometric curves (σ). The main effect of Reliability was significant, *F*(1.58, 39.55) = 4.45, *p* =.025, η²_p_ =.15, and Bayesian analysis provided weak evidence in favour of inclusion (*BF*_incl_ = 2.79), confirming that the intensity manipulation modulated temporal precision. Further confirming the effect of reliability, σ increased linearly from Low (*M* = 233.64 ms, *SD* = 75.81), through Medium (*M* = 255.94 ms, *SD* = 86.76), to High reliability (*M* = 266.31 ms, *SD* = 95.23), as indicated by a significant linear contrast, *F*(1, 25) = 5.72, *p* =.025, η²_p_ =.19. This pattern is consistent with the principle of inverse effectiveness, whereby the components of a multisensory stimulus are integrated more effectively when their individual salience is relatively weak (Holmes, 2009; Sarko et al., 2012). Likewise, in our paradigm, the least reliable (low-intensity) tone showed the greater perceptual benefit from flash-tone integration, relative to the more reliable tones. The main effect of Action did not reach significance, *F*(1, 25) = 3.84, *p* =.061, η²_p_ =.13, and received only weak evidence in favour of inclusion (*BF*_incl_ = 1.23), in the direction predicted by cue integration, with lower variability (σ) in temporal judgments for self-generated (*M* = 237.08 ms, *SD* = 74.60) than for externally-generated tones (*M* = 266.84 ms, *SD* = 100.78). The Action × Reliability interaction was not significant, *F*(2, 50) = 1.44, *p* =.25, η²_p_ =.05, and Bayesian analysis provided weak evidence in favour of the null (*BF*_incl_ = 0.60, equivalently *BF*_excl_ = 1.66). That is, the perceptual enhancement for judging self- over externally-generated tones was no greater for low-reliability tones than for medium- or high-reliability tones. This indicates that the action’s contribution to temporal precision does not represent a further reliability-weighted integration of action and outcome cues on top of the flash-tone integration.

### Point of Subjective Simultaneity (PSS)

To examine whether voluntary action and auditory signal reliability modulate the perceived timing of the tone, a second 2 × 3 repeated measures ANOVA (Action: Action vs. No Action × Reliability: High, Medium, Low) was conducted on PSS values. Descriptive statistics are presented in Table 1.

**Table 1.** Descriptive Statistics for PSS by Condition.

| **Condition** | ***M* (ms)** | ***SD*** |
|---|---|---|
| Action-High PSS | -125.22 | 32.42 |
| Action-Medium PSS | -133.89 | 46.07 |
| Action-Low PSS | -140.16 | 45.42 |
| No Action-High PSS | -90.48 | 64.80 |
| No Action-Medium PSS | -104.17 | 58.56 |
| No Action-Low PSS | -105.19 | 43.82 |

*Note. SD* = standard deviation

The analysis revealed a significant main effect of Action, *F*(1, 25) = 7.62, *p* =.011, η²_p_ =.23, and Bayesian analysis provided moderate evidence in favour of inclusion (*BF*_incl_ = 3.61). The perceived timing of the tone was significantly earlier in the Action condition (*M* =-133.09 ms, *SD* = 32.16) than in the No Action condition (*M* =-99.95 ms, *SD* = 51.68), indicating that voluntary action shifted the perceived onset of the tone approximately 33 ms closer to the moment of action (outcome binding effect). A significant main effect of Reliability was also found, *F*(2, 50) = 3.21, *p* =.049, η²_p_ =.11, though Bayesian analysis provided weak evidence in favour of exclusion (*BF*_incl_ = 0.55, equivalently *BF*_excl_ = 1.80). Therefore, this main effect should be interpreted with caution. The perceived timing of the tone became progressively earlier as tone reliability decreased, from High (*M* =-107.85 ms, *SD* = 34.92), through Medium (*M* =-119.03 ms, *SD* = 39.16), to Low reliability (*M* =-122.68 ms, *SD* = 30.97), a pattern confirmed by a significant linear contrast, *F*(1, 25) = 5.44, *p* =.028, η²_p_ =.18. This indicates that weaker, less reliable tones were perceived as occurring earlier in time. Bonferroni-corrected pairwise comparisons did not reveal any individual pair of reliability levels as significantly different (Low vs. Medium: mean difference =-3.65 ms, *p* >.99; Low vs. High: mean difference =-14.82 ms, *p* =.084; Medium vs. High: mean difference =-11.18 ms, *p* =.094), suggesting that the effect is better characterized as a graded monotonic trend than as a stepwise distinction between discrete levels. Importantly, the Action × Reliability interaction was not significant, *F*(2, 50) = 0.13, *p* =.88, η²_p_ <.01, and Bayesian analysis provided moderate evidence in favour of the null (*BF*_incl_ = 0.17, equivalently *BF*_excl_ = 5.78), indicating that the reliability driven shift in perceived tone timing was comparable across Action and No Action contexts. That is, the magnitude of outcome binding was equivalent across reliability levels (35 ms at High, 30 ms at Medium, 35 ms at Low), rather than growing larger for less reliable outcomes as a reliability-weighted integration account would predict (Figure 3).

**Figure 3.**
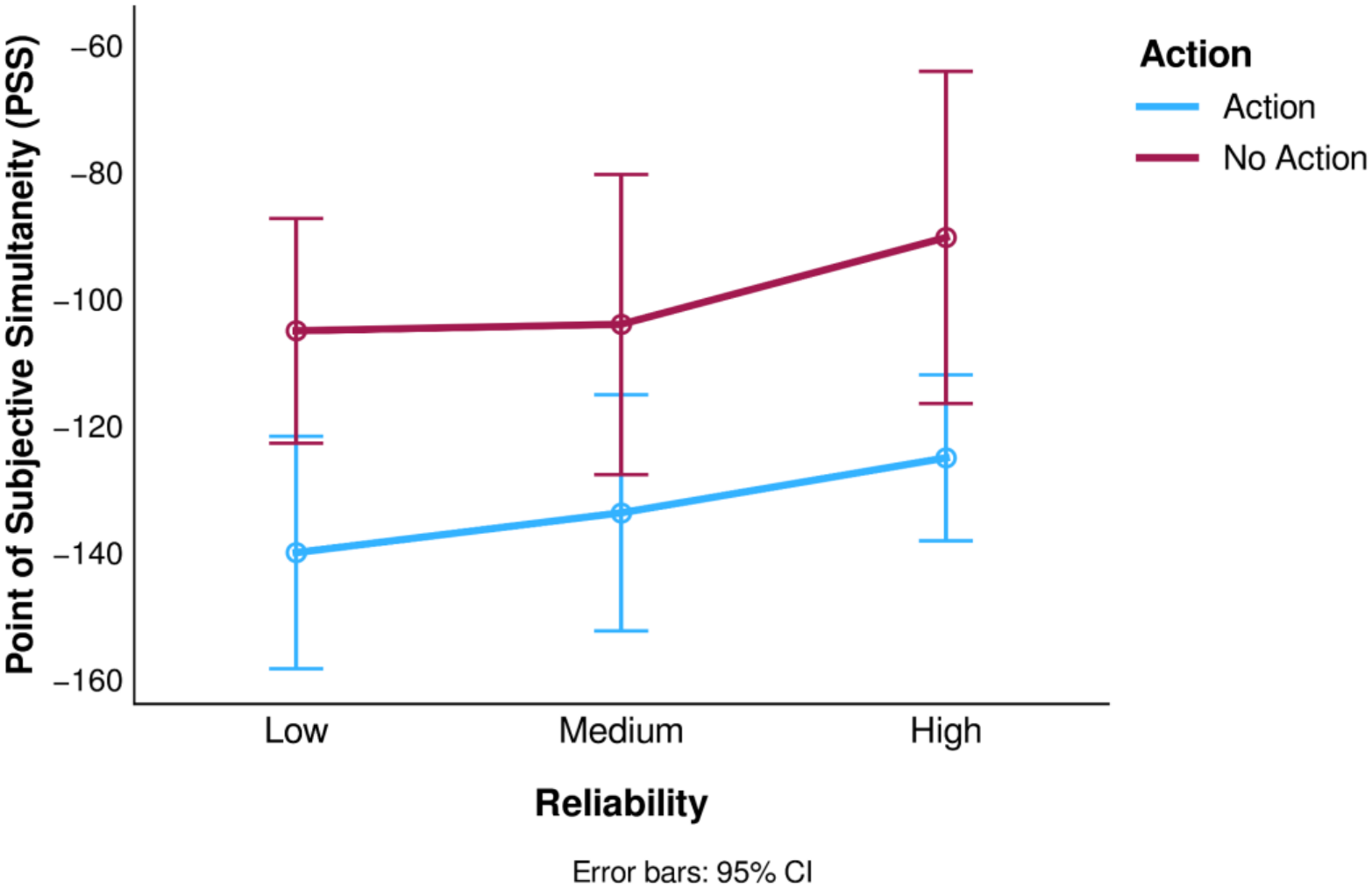
**Estimated marginal means of PSS (ms) as a function of Action condition (Action vs. No Action) and Outcome Reliability (High, Medium, Low)**

To examine whether there is an even closer, subject-specific link of temporal precision with the magnitude of outcome binding, Pearson correlations were computed between participants’ outcome binding values and σ at each reliability level and for the overall, separately for the Action and No Action conditions. No significant correlations emerged in either condition: at high reliability, *r*(24) =.06, *p* =.77 (Action) and *r*(24) =-.20, *p* =.34 (No Action); at medium reliability, *r*(24) =.32, *p* =.11 (Action) and *r*(24) =.01, *p* =.95 (No Action); at low reliability, *r*(24) =.08, *p* =.70 (Action) and *r*(24) =-.27, *p* =.19 (No Action); and overall, *r*(24) =.20, *p* =.33 (Action) and *r*(24) =-.21, *p* =.30 (No Action). Thus, outcome binding was not related to temporal precision within either condition.

Under a cue-integration account, however, the action-induced shift should scale with the precision gained from acting rather than with precision per se. We therefore correlated outcome binding with Δσ, computed as the No Action minus Action σ difference (σ No Action - σ Action). Δσ captures the degree to which precision was sharpened (positive values) or worsened (negative values) specifically as a result of performing a voluntary action, at each reliability level (high, medium, low) and collapsed across all trials (overall). Outcome binding correlated negatively with Δσ overall, *r*(24) =-.44, *p* =.024 (uncorrected). The correlations at each reliability level were in the same direction but did not reach significance: high, *r*(24) =-.31, *p* =.13; medium, *r*(24) =-.31, *p* =.12; low, *r*(24) =-.36, *p* =.068. That is, participants whose temporal precision benefited more from acting tended to show smaller, rather than larger, outcome binding, which is opposite to the positive relationship predicted by reliability-weighted integration of action and outcome cues. Because this effect rests on a single significant correlation that was not corrected for multiple comparisons, it should be interpreted with caution.

### EEG Results

Preprocessing was conducted offline in MATLAB R2024b using EEGLAB (v2025.0; Delorme & Makeig, 2004). Continuous data were high-pass filtered at 0.1 Hz (transition bandwidth 0.05 Hz) and low-pass filtered at 30 Hz (transition bandwidth 5 Hz) using zero-phase FIR filters. Data were re-referenced to the average of the two mastoids and downsampled to 256 Hz. Automated artifact rejection was performed using the clean_rawdata plugin (flatline criterion = 5 s, channel correlation threshold = 0.8, line noise criterion = 4 SD; artifact subspace reconstruction burst criterion = 20 SD, window criterion = 0.25), with bad bursts removed rather than reconstructed to preserve data integrity. Independent component analysis (ICA) was subsequently applied to the cleaned continuous data. Artifactual components were identified and removed automatically using ICLabel (Pion-Tonachini et al., 2019). A component was rejected if its probability for any single artifact class (muscle, eye, heart, line noise or channel noise) exceeded 90% and its probability of reflecting brain activity fell below 30%. Channels removed during automated artifact rejection were subsequently interpolated using spherical spline interpolation, restoring the full channel montage.

Epochs were extracted time locked to tone onset (-450 to +650 ms). In the Action condition, motor contamination of the auditory ERPs was addressed by subtracting each participant’s average motor related potential from the tone-locked epochs of the main experiment (e.g., Martikainen et al., 2005), isolating the auditory response from overlapping motor related cortical activity. Baseline correction (-200 to 0 ms relative to tone onset) was applied identically to both the No Action and the Action condition following subtraction, ensuring a common baseline for comparison.

The N1 and P2 components were quantified over two nested regions of interest (ROIs), with the P2 ROI comprising a subset of the N1 ROI. N1 mean amplitude (Figure 4) was computed within a 60-120 ms post-stimulus window over a symmetric fronto-central ROI (AFz, Fz, FCz, Cz, CPz, AF3, AF4, F1, F2, FC1, FC2, FC3, FC4, C1, C2), consistent with the vertex-maximal topography reported for the auditory N1 (Näätänen & Picton, 1987). P2 mean amplitude (Figure 5) was computed over a more central subset of this ROI (CPz, Cz, FCz, C1, C2), derived from grand average data collapsed across Action and Reliability conditions. This resulted in a symmetric 150-190 ms window, centred on the median subject-level P2 peak latency.

**Figure 4.**
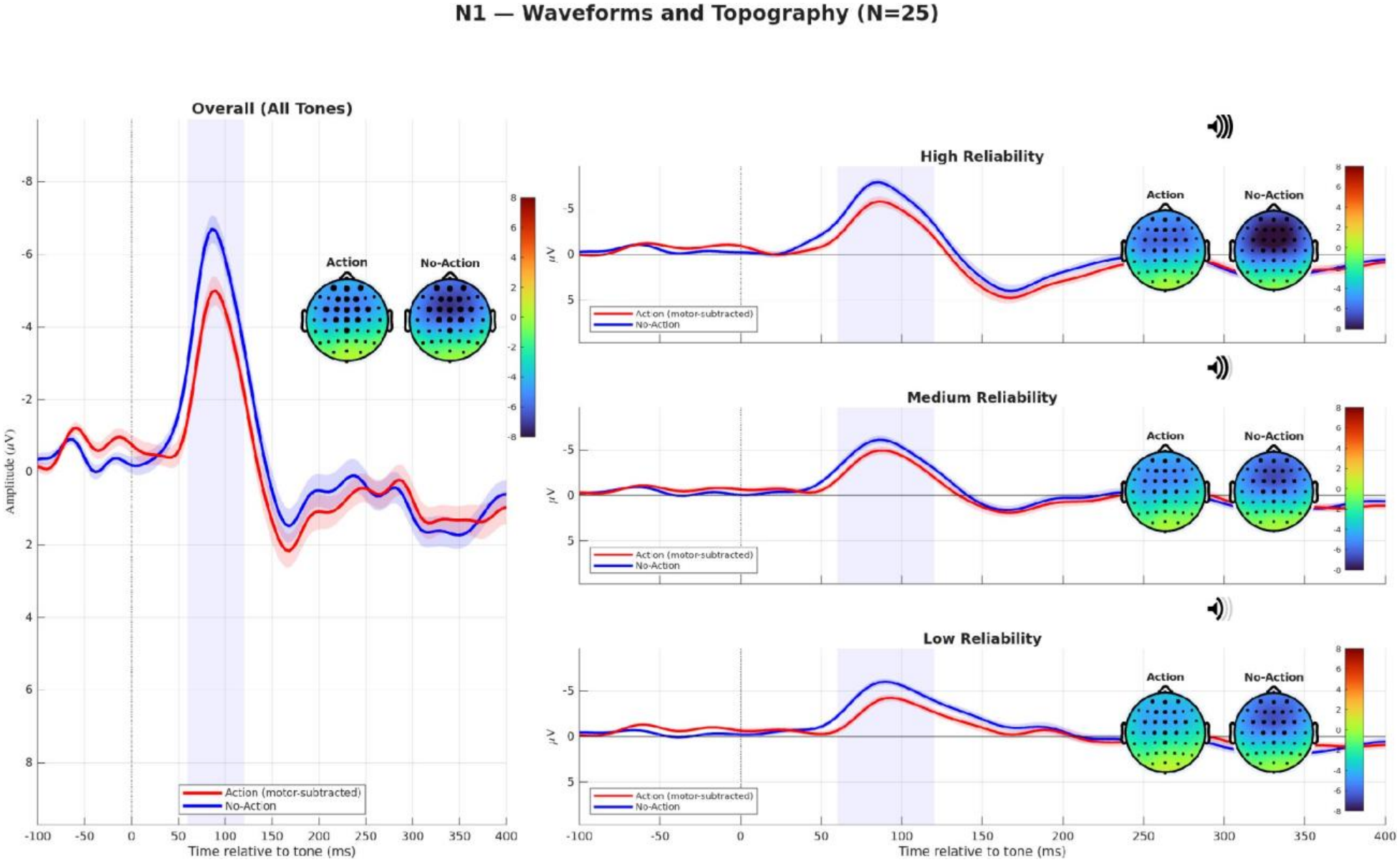
Grand-Average Auditory N1 Waveforms and Scalp Topography. *Note.* Grand-average event-related potentials (ERPs) at the fronto-central N1 region of interest (AFz, Fz, FCz, Cz, CPz, AF3, AF4, F1, F2, FC1, FC2, FC3, FC4, C1, C2), shown for the Action (motor-subtracted; red) and No Action (blue) conditions, collapsed across all tone intensities (left panel) and split by reliability level (right panels; loudspeaker icons show different tone intensities). The vertical dotted line marks tone onset. Negative amplitudes are plotted upwards, following standard ERP convention. The shaded region on each waveform marks the N1 analysis window (60-120 ms post-stimulus). Scalp topographies show mean amplitude within ±15 ms of the grand average N1 peak for the Action and No Action conditions at each reliability level, plotted on a fixed colour scale (-8 to 8 µV) for direct comparison across panels. Enlarged electrode markers indicate the N1 region of interest.

**Figure 5.**
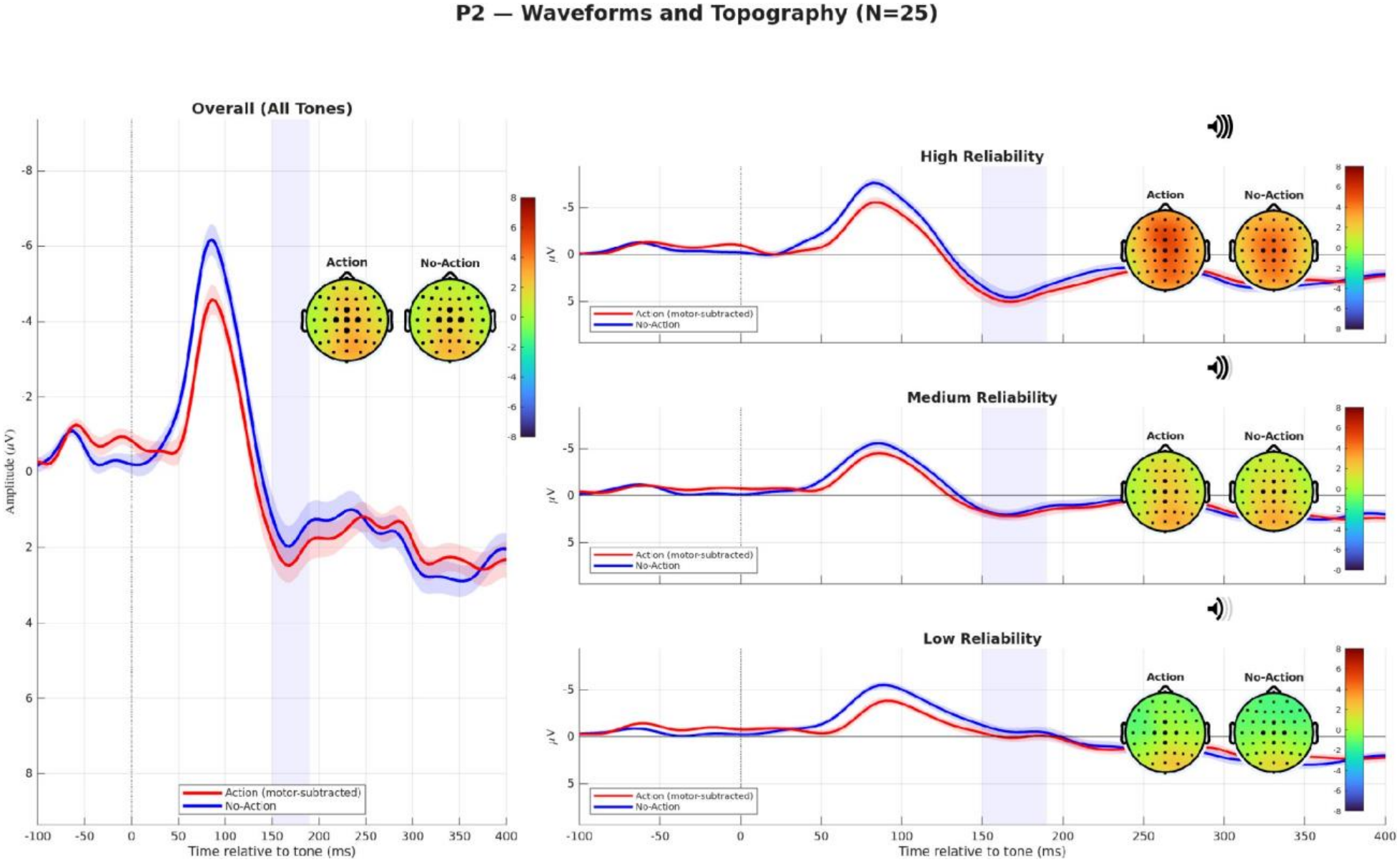
Grand-Average Auditory P2 Waveforms and Scalp Topography. *Note.* Grand-average event-related potentials (ERPs) at the central P2 region of interest (CPz, Cz, FCz, C1, C2), shown for the Action (motor-subtracted; red) and No Action (blue) conditions, collapsed across all tone intensities (left panel) and split by reliability level (right panels; loudspeaker icons show different tone intensities). The vertical dotted line marks tone onset. Negative amplitudes are plotted upwards, following standard ERP convention. The shaded region on each waveform marks the P2 analysis window (150-190 ms post-stimulus). Scalp topographies show mean amplitude within ±15 ms of the grand-average P2 peak for the Action and No Action conditions at each reliability level, plotted on a fixed colour scale (-8 to 8 µV) for direct comparison across panels. Enlarged electrode markers indicate the P2 region of interest.

Of the 30 participants, five were excluded from the ERP analyses: two due to recording artifacts in the No Action condition (broken external electrode) and three due to an insufficient number of trials and/or outlying ERP responses, resulting in a final sample of *N* = 25.

### N1 mean amplitude

The main effect of Action was significant, *F*(1, 24) = 16.74, *p* <.001, η²_p_ =.41, and Bayesian analysis provided extreme evidence in favour of inclusion (*BF*_incl_ = 146.0), with a mean SA effect of approximately 1.59 µV (*M* =-3.79 µV, *SD* = 1.74 for self-generated vs. *M* =-5.38 µV, *SD* = 1.74 for externally generated tones). The main effect of Reliability was also significant, *F*(1.41, 33.74) = 14.48, *p* <.001, η²_p_ =.38, and was likewise supported by extreme evidence in the Bayesian analysis (*BF*_incl_ = 3772), carried by a significant linear trend, *F*(1, 24) = 18.34, *p* <.001, η²_p_ =.43, with the quadratic component non-significant, *F*(1, 24) = 3.68, *p* =.067, η²_p_ =.13 (Low: *M* =-4.08 µV, *SD* = 1.36; Medium: *M* =-4.40 µV, *SD* = 1.44; High: *M* =-5.28 µV, *SD* = 1.90). Bonferroni-corrected pairwise comparisons showed the High condition differing from both Low and Medium (both *p* ≤.005), with Low and Medium not differing (*p* =.097). The Action × Reliability interaction was significant, *F*(2, 48) = 4.11, *p* =.022, η²_p_ =.15, and Bayesian analysis provided moderate evidence in favour of inclusion (*BF*_incl_ = 8.68), converging with the frequentist result. The interaction was driven by a significant quadratic component, *F*(1, 24) = 9.92, *p* =.004, η²_p_ =.29, with the linear component non-significant, *F*(1, 24) = 0.09, *p* =.77, η²_p_ <.01. Follow-up comparisons showed significant attenuation at all three reliability levels (low: 1.79 µV, *p* <.001; medium: 1.10 µV, *p* =.024; high: 1.89 µV, *p* <.001). That is, attenuation did not decrease progressively from the least to the most reliable tones, as a reliability-weighted integration account would predict, but was comparable at low and high reliability and weakest at medium reliability. The latter was due to the N1 response to externally generated tones, which did not increase from low to medium reliability (*M* =-4.97 vs.-4.95 µV, *p* >.99), whereas the N1 response to self-generated tones did (*M* =-3.18 vs.-3.85 µV, *p* =.043; Figure 6A).

**Figure 6.**
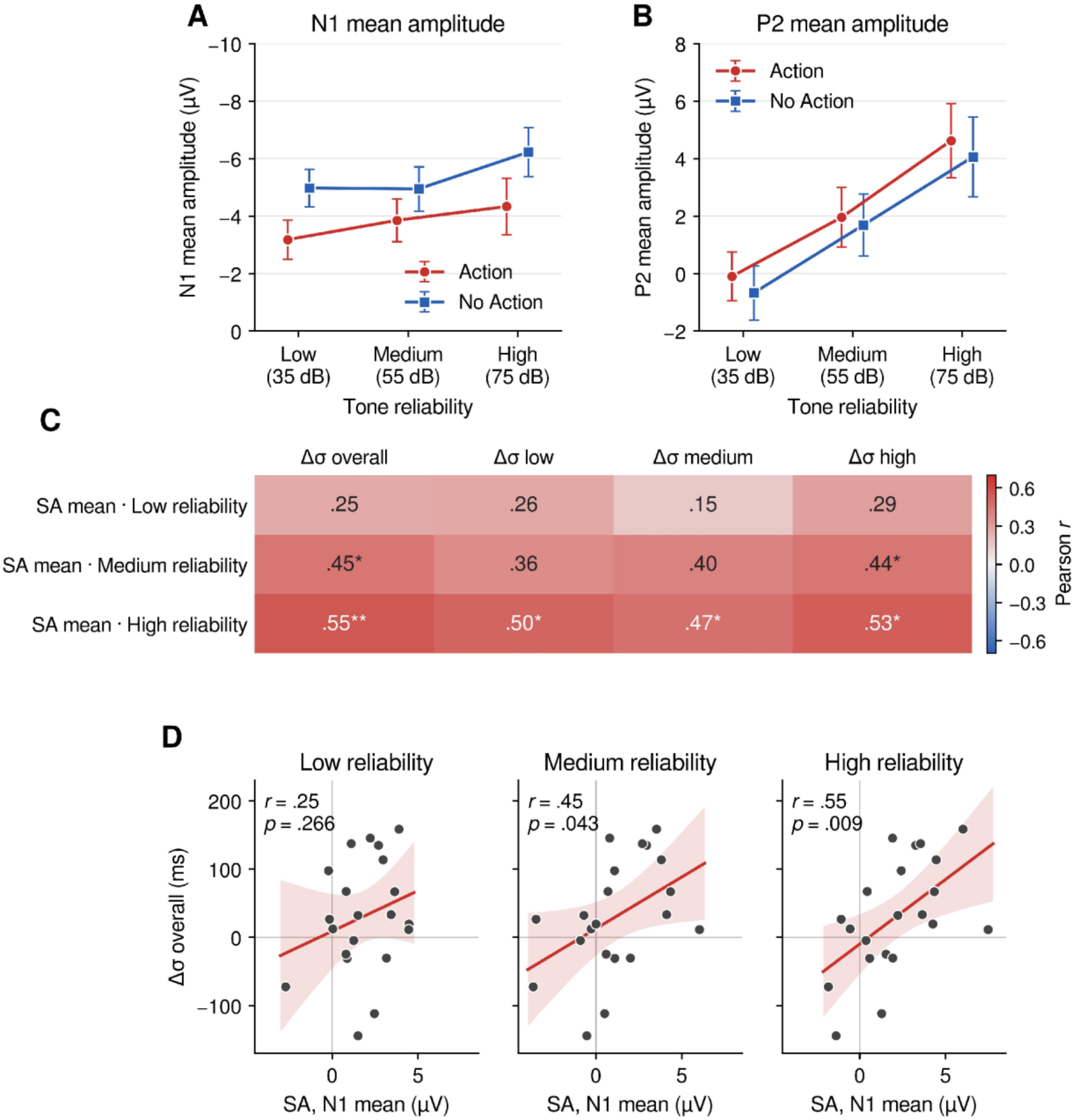
N1 and P2 Mean Amplitudes and the Relationship Between N1 Sensory Attenuation and Temporal Precision Gain. *Note.* (A) N1 mean amplitude at the fronto-central region of interest (AFz, Fz, FCz, Cz, CPz, AF3, AF4, F1, F2, FC1, FC2, FC3, FC4, C1, C2; 60-120 ms) and (B) P2 mean amplitude at the central region of interest (CPz, Cz, FCz, C1, C2; 150-190 ms) for self-generated (Action; red circles) and externally generated (No Action; blue squares) tones at each reliability level (Low: 35 dB SPL, Medium: 55 dB SPL, High: 75 dB SPL), *N* = 25. Values are estimated marginal means; error bars show 95% confidence intervals. N1 amplitudes are plotted with negative values upward, following ERP convention. (C) Pearson correlations between sensory attenuation (SA) at each reliability level and Δσ, overall and per reliability level, *N* = 21. SA was computed as Action minus No Action N1 mean amplitude, so that positive values indicate attenuation; Δσ was computed as No Action minus Action σ, so that positive values indicate greater temporal precision for self-generated tones. (D) Individual participants’ SA plotted against Δσ overall at each reliability level, with least-squares regression lines and 95% confidence bands. *p* values are uncorrected. * *p* <.05. ** *p* <.01.

### P2 mean amplitude

There was no main effect of Action, *F*(1, 24) = 0.74, *p* =.40, η²_p_ =.03 (Figure 6B), and Bayesian analysis provided weak evidence in favour of the null (*BF*_incl_ = 0.47, equivalently *BF*_excl_ = 2.13; *M* = 2.16 µV, *SD* = 2.38 for self-generated vs. *M* = 1.69 µV, *SD* = 2.64 for externally generated tones). There was a very large main effect of Reliability, *F*(1.42, 34.01) = 131.77, *p* <.001, η²_p_ =.85, overwhelmingly corroborated by the Bayesian analysis (*BF*_incl_ → ∞), carried by a strong linear contrast, *F*(1, 24) = 176.25, *p* <.001, η²_p_ =.88 (*M* =-0.38 µV, *SD* = 1.80; *M* = 1.82 µV, *SD* = 2.07; and *M* = 4.34 µV, *SD* = 2.82 for Low, Medium, and High; all Bonferroni-corrected pairwise *p* <.001). The Action × Reliability interaction was not significant, *F*(2, 48) = 0.45, *p* =.64, η²_p_ =.02, and Bayesian analysis provided moderate evidence in favour of the null (*BF*_incl_ = 0.24, equivalently *BF*_excl_ = 4.18).

### EEG-Behaviour Correlations

To explore a potential even closer, subject-specific link between the behavioural and EEG measures, Pearson correlations were computed in the subsample with complete behavioural and ERP data (*N* = 21). Neither SA nor N1 amplitude (Action, No Action) was significantly associated with PSS or outcome binding at any reliability level or overall, all |*r*(19)| ≤.33, all *p*s ≥.15. This null pattern is consistent with a dissociation between the neural and the behavioural markers of SoA.

To assess whether the magnitude of SA tracked the behavioural precision benefit from acting, Pearson correlations were computed between SA and Δσ. Δσ was computed as the No Action minus Action σ difference, capturing the degree to which precision was sharpened (or worsened) specifically as a result of performing a voluntary action, at each reliability level (low, medium, high) and collapsed across all trials (overall).

Significant correlations were concentrated at high reliability, with SA at medium reliability also showing two significant associations (Δσ-overall, Δσ-high; Figure 6C). At high reliability, SA correlated significantly with all four Δσ measures: Δσ-overall, *r*(19) =.55, *p* =.009; Δσ-low, *r*(19) =.50, *p* =.020; Δσ-medium, *r*(19) =.47, *p* =.032; and Δσ-high, *r*(19) =.53, *p* =.013 (Figure 6D). At medium reliability, SA correlated significantly with Δσ-overall, *r*(19) =.45, *p* =.043, and Δσ-high, *r*(19) =.44, *p* =.044, but not with Δσ-low, *r*(19) =.36, *p* =.11, or Δσ-medium, *r*(19) =.40, *p* =.072. At low reliability, no correlation reached significance, *r*s(19) =.15-.29, *p*s ≥.202.

This provides some evidence that the more strongly a participant’s neural response was attenuated by acting (i.e., the larger their SA), the greater their action-related precision benefit (Δσ). However, given the number of correlations conducted across reliability levels and Δσ measures, this pattern should be considered exploratory and would benefit from confirmation in an independent or pre-registered sample.

## Discussion

In this study, we tested whether voluntary action and stimulus reliability shape the time perception and neural processing of an auditory outcome through independent mechanisms or through shared reliability-weighted integration. Using a simultaneity judgment paradigm in which the reliability of self- and externally-generated tones was manipulated, two behavioural effects emerged. First, voluntary action produced a reliable shift in perceived tone timing, with self-generated tones perceived as occurring earlier than externally generated ones (i.e., outcome binding). Second, tone reliability independently modulated temporal perception, with lower intensity tones perceived as occurring earlier regardless of action context. Importantly, the strength of outcome binding did not vary with auditory reliability, a dissociation that directly challenges cue-integration accounts of outcome binding. Furthermore, outcome binding was unrelated to temporal precision, and acting did not reliably improve precision at the group level. Electrophysiologically, both N1 and P2 amplitudes were modulated by outcome reliability, but SA was evident only at the N1, potentially reflecting the absence of temporal predictability differences between self- and externally-generated tones in our paradigm and the distinct aspects of agency each component captures. Exploratory EEG-behaviour correlations showed that SA and outcome binding were uncorrelated across participants. However, the magnitude of SA at high reliability was positively associated with the action-related temporal precision benefit (Δσ), suggesting that participants who showed stronger neural attenuation also benefited from a greater sharpening of temporal precision from acting. This may reflect the higher signal-to-noise ratio of the 75 dB tones, which allows the motor-based prediction to be more precisely matched to the incoming input, so that acting leads to a greater precision gain.

Unlike earlier studies that calibrated intensity to each participant’s detection threshold (Klaffehn et al., 2021; Wolpe et al., 2013), we presented fixed, clearly supra-threshold intensities separated by large steps. Two considerations motivated this choice. First, near-threshold stimuli are detected only probabilistically, which would have confounded reliability with detectability. Second, outcome intensity biases the perception of self-generated outcomes in opposite directions, attenuating perceived loudness for loud sounds but enhancing near-threshold ones (Paraskevoudi & SanMiguel, 2021). Using only supra-threshold intensities avoided this reversal of the perceptual SA effect.

The reliability manipulation of the outcome tone was in the direction predicted by the multisensory, cue-integration framework. That is, as auditory reliability decreased, the PSS shifted further towards flash-first for both self- and externally-generated tones, consistent with reduced weighting of a less reliable signal in the flash-tone integration. Voluntary action added a constant temporal pull on top of this baseline flash-tone integration. This does not follow a pure cue-integration account, which predicts an inverse relationship between reliability and binding strength. Instead, our findings align with Wolpe et al. (2013), where observed differences in outcome binding were driven by baseline rather than operant time estimation errors, with no reciprocal relationship between action and tone binding, and no reduction in variability when both cues were available. Wolpe and colleagues proposed a pre-activation account of outcome binding, where an efference copy pre-activates the expected tone’s representation ahead of its occurrence (Waszak et al., 2012). As our design also employed a fixed action-outcome interval, participants’ perceived timing of the outcome tone was likely shaped by temporal prediction of tone onset, consistent with the pre-activation account, rather than reliability-weighted cue-integration. Our findings also align with those of Haering and Kiesel (2014), who measured IB to validly or invalidly predicted outcomes. Across four experiments using both time estimation and Libet clock methods, they found that binding magnitude was not influenced by the validity of the action-effect prediction, regardless of paradigm, modality, percentage of valid trials, or action-outcome interval.

Not all prior work supports the pre-activation account. Yamamoto (2020) reported a reciprocal relationship between outcome binding and reliability in a Libet clock paradigm, manipulating reliability via the identity of a visual outcome (a flash of the moving clock hand vs. clock rim). Time judgments of clock-hand flashes were more precise than clock-rim flashes, providing an indirect, attention-based manipulation of precision rather than a direct sensory-noise manipulation as in the present and other studies (Klaffehn et al., 2021; Wolpe et al., 2013). Action binding was stronger and outcome binding weaker for the more precise clock-hand flashes, driven by the operant condition, but overall precision did not improve between operant and baseline conditions, suggesting sub-optimal rather than ideal-observer integration. We suggest that the contradictory findings between Yamamoto’s study and those of ours and Wolpe et al. may reflect differences in outcome modality (visual vs. auditory) and in how reliability was manipulated (feature-based attention vs. signal intensity), pointing to the need for further systematic investigation.

At the neurophysiological level, self-generated tones produced smaller N1 amplitudes than externally-generated tones, replicating the classical sensory suppression effect (Baess et al., 2011; Timm et al., 2014). SA was present at all reliability levels and did not decrease with increasing reliability, consistent with feedforward accounts of SA, whereby N1 suppression reflects prediction (i.e., an efference copy signaling that the sensory feedback is self-caused) rather than reliability-dependent weighting of the sensory outcome. Similarly, Baess et al. (2008) found N1 attenuation for self-initiated tones when frequency and onset were entirely unpredictable, showing self-initiation alone to be sufficient for attenuation, although attenuation was larger when outcome frequency was predictable.

In contrast, we observed no SA at the P2, possibly due to the constant temporal predictability of both self- and externally-generated tones. Temporal predictability is one of the confounds inherent in the typical comparison between self- and externally-generated, uncued tones (see Hughes et al., 2013). To control for this, our study employed a fixed interval between fixation cross offset and tone onset, so that both self- and externally-generated tones were temporally predictable, whereas the first also involved temporal control. Klaffehn et al. (2019) used a similar approach and found that N1 attenuation persisted when self- and externally-generated tones were matched for temporal predictability, whereas P2 attenuation did not, mirroring our results. Similarly, Lange (2011) found SA in N1 for self-initiated tones occurring at both predictable and unpredictable intervals, and Egan et al. (2023) showed that the P2 for predictable (cued) tones was attenuated compared to unpredictable (uncued) tones. Therefore, although N1 and P2 suppression may commonly co-occur (Horváth, 2015), evidence of their functional dissociation (Knolle et al., 2013) reinforces the view that SA of the N1 reflects sensorimotor prediction mechanisms, while modulations of P2 may be more context dependent. SA at the N1 has been proposed to reflect the feeling of agency (FoA), a lower level and non-conceptual sense of being an agent, while modulations of the P2 may instead reflect a higher level, explicit judgment of agency (JoA; Egan et al., 2026). Our findings align with this proposal, as our paradigm captured differences in the feeling of agency via SA at the N1. A JoA, however, was not involved, as participants were never asked to reflect on their agentic experience, consistent with the absence of action-related modulation at the P2.

Additionally, we found that larger SA at high, and to a lesser extent medium, reliability was associated with greater temporal precision enhancement, which can be situated within active inference accounts of SA. Brown et al. (2013) proposed that SA arises from active inference as a necessary consequence of reducing sensory precision during movement to allow proprioceptive predictions to incite movement. A global reduction in sensory precision would be expected to impair temporal judgments of self-generated outcomes. It is plausible, however, that SA specifically targets the non-temporal features of the self-generated tone (e.g., identity, intensity), which are predicted and cancelled by the efference copy. Under this account, individuals who show greater SA at the N1 may down-weight the non-temporal features of the tone more effectively. This would free up attentional resources, which could then be redistributed towards the tone’s temporal dimension. As a result, these individuals would gain the greatest temporal precision when judging self-generated outcomes. This may also explain why the precision benefit was mainly observed at medium and high intensities. This account remains speculative and correlational and should be considered alongside forward-model/efference-copy accounts of SA.

Together, our results indicate that action and outcome reliability shape perception through separable, additive mechanisms, challenging cue-integration accounts of outcome binding and supporting a predictive, pre-activation-based mechanism. This dissociation has implications for studying SoA disruptions in clinical populations. IB magnitude is abnormally increased in schizophrenia, Parkinson’s disease under dopaminergic medications or with impulsive-compulsive symptomatology, and cortico-basal syndrome, but decreased in Tourette’s syndrome and functional movement disorders (Moccia et al., 2024). This pattern is typically attributed to an imbalance between predictive and retrospective contributions to agency. As our paradigm isolates a predictive, pre-activation-based mechanism for outcome binding, it offers a way to test which component of IB is impaired in these populations. Similarly, the dissociation between SA at the N1 and P2 components offers a way to differentiate the FoA from JoA disruptions in these populations, and in altered states, such as dissociation, where implicit and explicit agency measures diverge.

## Data and Code Availability

De-identified behavioural and EEG data, as well as the experimental and analysis codes, are publicly available on https://doi.org/10.5281/zenodo.23411205.

## Author contributions

Conceptualization: ECL, TN, AV. Investigation: ECL, NE. Formal Analysis: ECL. Data Curation: ECL. Software: ECL, TN. Visualization: ECL. Methodology: ECL, TN, AV. Validation: TN, AV. Funding Acquisition: ECL, TN, AV. Resources: TN, NE. Project Administration: ECL, NE, AV, TN. Supervision: TN, AV. Writing - Original Draft Preparation: ECL. Writing - Review & Editing: ECL, TN, AV.

## Acknowledgments

The authors would like to thank Dr. Peter Vavra for the EEG and technical setup, and Dr. Emanuele Porcu and Manuela Kuhn for their help with data management.

## References

Arrighi, R., Alais, D., & Burr, D. (2006). Perceptual synchrony of audiovisual streams for natural and artificial motion sequences. Journal of Vision, 6(3), 6. 10.1167/6.3.6

Baess, P., Horváth, J., Jacobsen, T., & Schröger, E. (2011). Selective suppression of self-initiated sounds in an auditory stream: An ERP study. Psychophysiology, 48(9), 1276–1283. 10.1111/j.1469-8986.2011.01196.x

Baess, P., Jacobsen, T., & Schröger, E. (2008). Suppression of the auditory N1 event-related potential component with unpredictable self-initiated tones: Evidence for internal forward models with dynamic stimulation. International Journal of Psychophysiology, 70(2), 137–143. 10.1016/j.ijpsycho.2008.06.005

Baldo, M. V., & Caticha, N. (2005). Computational neurobiology of the flash-lag effect. Vision Research, 45(20), 2620–2630. 10.1016/j.visres.2005.04.014

Blakemore, S. J., Frith, C. D., & Wolpert, D. M. (1999). Spatio-temporal prediction modulates the perception of self-produced stimuli. Journal of Cognitive Neuroscience, 11(5), 551–559. 10.1162/089892999563607

Blakemore, S. J., Wolpert, D. M., & Frith, C. D. (1998). Central cancellation of self-produced tickle sensation. Nature Neuroscience, 1(7), 635–640. 10.1038/2870

Brainard, D. H. (1997). The Psychophysics Toolbox. Spatial Vision, 10(4), 433–436. 10.1163/156856897X00357

Brown, H., Adams, R. A., Parees, I., Edwards, M., & Friston, K. (2013). Active inference, sensory attenuation and illusions. Cognitive Processing, 14(4), 411–427. 10.1007/s10339-013-0571-3

Delorme, A., & Makeig, S. (2004). EEGLAB: An open source toolbox for analysis of single-trial EEG dynamics including independent component analysis. Journal of Neuroscience Methods, 134(1), 9–21. 10.1016/j.jneumeth.2003.10.009

Dewey, J. A., & Knoblich, G. (2014). Do implicit and explicit measures of the sense of agency measure the same thing? PLoS ONE, 9(10), e110118. 10.1371/journal.pone.0110118

Egan, S., Ghio, M., & Bellebaum, C. (2023). Auditory N1 and P2 attenuation in action observation: An event-related potential study considering effects of temporal predictability and individualism. Biological Psychology, 180, 108575. 10.1016/j.biopsycho.2023.108575

Egan, S., Weber, C., Ghio, M., & Bellebaum, C. (2026). I, you, robot: Attenuation for auditory outcomes of actions performed by different agents shows distinct patterns for N1 and P2 amplitudes. Biological Psychology, 205, 109241. 10.1016/j.biopsycho.2026.109241

Ernst, M. O., & Banks, M. S. (2002). Humans integrate visual and haptic information in a statistically optimal fashion. Nature, 415(6870), 429–433. 10.1038/415429a

Ernst, M. O., & Bülthoff, H. H. (2004). Merging the senses into a robust percept. Trends in Cognitive Sciences, 8(4), 162–169. 10.1016/j.tics.2004.02.002

Frith, C. D., Blakemore, S., & Wolpert, D. M. (2000). Explaining the symptoms of schizophrenia: Abnormalities in the awareness of action. Brain Research Reviews, 31(2-3), 357–363. 10.1016/s0165-0173(99)00052-1

Haering, C., & Kiesel, A. (2014). Intentional binding is independent of the validity of the action effect’s identity. Acta Psychologica, 152, 109–119. 10.1016/j.actpsy.2014.07.015

Haggard, P. (2005). Conscious intention and motor cognition. Trends in Cognitive Sciences, 9(6), 290–295. 10.1016/j.tics.2005.04.012

Haggard, P. (2017). Sense of agency in the human brain. Nature Reviews Neuroscience, 18(4), 196–207. 10.1038/nrn.2017.14

Haggard, P., Clark, S., & Kalogeras, J. (2002). Voluntary action and conscious awareness. Nature Neuroscience, 5(4), 382–385. 10.1038/nn827

Han, N., Jack, B. N., Hughes, G., & Whitford, T. J. (2022). The role of action-effect contingency on sensory attenuation in the absence of movement. Journal of Cognitive Neuroscience, 34(8), 1488–1499. 10.1162/jocn_a_01867

Harms, C., & Lakens, D. (2018). Making ‘null effects’ informative: Statistical techniques and inferential frameworks. Journal of Clinical and Translational Research, 3, 382–393. 10.18053/jctres.03.2017S2.007

Holmes, N. P. (2009). The principle of inverse effectiveness in multisensory integration: Some statistical considerations. Brain Topography, 21(3-4), 168–176. 10.1007/s10548-009-0097-2

Horváth, J. (2015). Action-related auditory ERP attenuation: Paradigms and hypotheses. Brain Research, 1626, 54–65. 10.1016/j.brainres.2015.03.038

Hughes, G., Desantis, A., & Waszak, F. (2013). Mechanisms of intentional binding and sensory attenuation: The role of temporal prediction, temporal control, identity prediction, and motor prediction. Psychological Bulletin, 139(1), 133–151. 10.1037/a0028566

Klaffehn, A. L., Baess, P., Kunde, W., & Pfister, R. (2019). Sensory attenuation prevails when controlling for temporal predictability of self-and externally generated tones. Neuropsychologia, 132, 107145. 10.1016/j.neuropsychologia.2019.107145

Klaffehn, A. L., Sellmann, F. B., Kirsch, W., Kunde, W., & Pfister, R. (2021). Temporal binding as multisensory integration: Manipulating perceptual certainty of actions and their effects. *Attention*, Perception & Psychophysics, 83(8), 3135–3145. 10.3758/s13414-021-02314-0

Knolle, F., Schröger, E., & Kotz, S. A. (2013). Cerebellar contribution to the prediction of self-initiated sounds. Cortex, 49(9), 2449–2461. 10.1016/j.cortex.2012.12.012

Lange, K. (2011). The reduced N1 to self-generated tones: An effect of temporal predictability? Psychophysiology, 48(8), 1088–1095. 10.1111/j.1469-8986.2010.01174.x

Legaspi, R., & Toyoizumi, T. (2019). A Bayesian psychophysics model of sense of agency. Nature Communications, 10(1), 4250. 10.1038/s41467-019-12170-0

Majchrowicz, B., & Wierzchoń, M. (2021). Sensory attenuation of action outcomes of varying amplitude and valence. Consciousness and Cognition, 87, 103058. 10.1016/j.concog.2020.103058

Martikainen, M. H., Kaneko, K., & Hari, R. (2005). Suppressed responses to self-triggered sounds in the human auditory cortex. Cerebral Cortex, 15(3), 299–302. 10.1093/cercor/bhh131

Moccia, L., di Luzio, M., Conte, E., Modica, M., Ambrosecchia, M., Ardizzi, M., Lanzotti, P., Kotzalidis, G. D., Janiri, D., Di Nicola, M., Janiri, L., Gallese, V., & Sani, G. (2024). Sense of agency and its disturbances: A systematic review targeting the intentional binding effect in neuropsychiatric disorders. Psychiatry and Clinical Neurosciences, 78(1), 3–18. 10.1111/pcn.13601

Moore, J. W., & Obhi, S. S. (2012). Intentional binding and the sense of agency: A review. Consciousness and Cognition, 21(1), 546–561. 10.1016/j.concog.2011.12.002

Moore, J. W., Lagnado, D., Deal, D. C., & Haggard, P. (2009). Feelings of control: Contingency determines experience of action. Cognition, 110(2), 279–283. 10.1016/j.cognition.2008.11.006

Näätänen, R., & Picton, T. (1987). The N1 wave of the human electric and magnetic response to sound: A review and an analysis of the component structure. Psychophysiology, 24(4), 375–425. 10.1111/j.1469-8986.1987.tb00311.x

Paraskevoudi, N., & SanMiguel, I. (2021). Self-generation and sound intensity interactively modulate perceptual bias, but not perceptual sensitivity. Scientific Reports, 11(1), 17103. 10.1038/s41598-021-96346-z

Pion-Tonachini, L., Kreutz-Delgado, K., & Makeig, S. (2019). ICLabel: An automated electroencephalographic independent component classifier, dataset, and website. NeuroImage, 198, 181–197. 10.1016/j.neuroimage.2019.05.026

Sarko, D. K., Nidiffer, A. R., Powers III, A. R., Ghose, D., Hillock-Dunn, A., Fister, M. C., Krueger, J., & Wallace, M. T. (2012). Spatial and temporal features of multisensory processes: Bridging animal and human studies. In M. M. Murray & M. T. Wallace (Eds.), The neural bases of multisensory processes. CRC Press/Taylor & Francis.

Stone, J. V., Hunkin, N. M., Porrill, J., Wood, R., Keeler, V., Beanland, M., Port, M., & Porter, N. R. (2001). When is now? Perception of simultaneity. Proceedings of the Royal Society of London. Series B: Biological Sciences, 268(1462), 31–38. 10.1098/rspb.2000.1326

Synofzik, M., Vosgerau, G., & Voss, M. (2013). The experience of agency: An interplay between prediction and postdiction. Frontiers in Psychology, 4, 127. 10.3389/fpsyg.2013.00127

Tanaka, T. (2024). Evaluating the Bayesian causal inference model of intentional binding through computational modeling. Scientific Reports, 14(1), 2979. 10.1038/s41598-024-53071-7

Timm, J., SanMiguel, I., Keil, J., Schröger, E., & Schönwiesner, M. (2014). Motor intention determines sensory attenuation of brain responses to self-initiated sounds. Journal of Cognitive Neuroscience, 26(7), 1481–1489. 10.1162/jocn_a_00552

Waszak, F., Cardoso-Leite, P., & Hughes, G. (2012). Action effect anticipation: Neurophysiological basis and functional consequences. Neuroscience & Biobehavioral Reviews, 36(2), 943–959. 10.1016/j.neubiorev.2011.11.004

Wegner, D. M., & Wheatley, T. (1999). Apparent mental causation: Sources of the experience of will. American Psychologist, 54(7), 480–492. 10.1037/0003-066X.54.7.480

Wolpe, N., Haggard, P., Siebner, H. R., & Rowe, J. B. (2013). Cue integration and the perception of action in intentional binding. Experimental Brain Research, 229(3), 467–474. 10.1007/s00221-013-3419-2

Yamamoto, K. (2020). Cue integration as a common mechanism for action and outcome bindings. Cognition, 205, 104423. 10.1016/j.cognition.2020.104423

Yoshie, M., & Haggard, P. (2013). Negative emotional outcomes attenuate sense of agency over voluntary actions. Current Biology, 23(20), 2028–2032. 10.1016/j.cub.2013.08.034

Zampini, M., Shore, D. I., & Spence, C. (2003). Audiovisual temporal order judgments. Experimental Brain Research, 152(2), 198–210. 10.1007/s00221-003-1536-z

